# Closing the Loop: Enabling Cyclization in AlphaFold 3 for Protein–Cyclic Peptide Complex Modeling

**DOI:** 10.64898/2026.12.07.771887

**Authors:** Kunying Niu, Rui Zhan, You Xu, Jing Huang

**Affiliations:** State Key Laboratory of Gene Expression, School of Life Sciences, Westlake University, 600 Dunyu Road, Hangzhou, Zhejiang 310030, China; Westlake Laboratory of Life Sciences and Biomedicine, 18 Shilongshan Road, Hangzhou, Zhejiang 310024, China

**Keywords:** cyclic peptide, conformational sampling, peptide-protein docking, complex structure prediction, representation

## Abstract

Cyclization expands the therapeutic potential of peptides by reshaping their conformational landscapes through diverse covalent constraints. Although diffusion-based structural prediction methods such as AlphaFold 3 (AF3) enable unified all-atom complex modeling, how best to represent cyclic peptides for accurate prediction of their conformation and target recognition remains unclear. Here, we systematically compare five training-free AF3 modeling strategies on *cp40*, a post-cutoff dataset of 40 protein–cyclic peptide complex structures spanning diverse cyclization chemistries. Modeling cyclic peptides as SMILES-defined ligands recovered the intended cyclization bonds but yielded generally poorer peptide conformations and binding poses than approaches retaining amino-acid information. Analyses of internal geometry and backbone conformational preferences highlight the importance of residue-level structural priors for peptide conformational sampling. We introduce two modeling strategies that combine cyclization chemistry with residue-level information through input design, improving prediction performance over baseline approaches. Together, these results establish that closure topology and conformational organization impose complementary requirements for accurate structure prediction and provide practical strategies and benchmarks to advance cyclic peptide modeling and design.

## Introduction

Peptides have become an important therapeutic modality, occupying a molecular space between small molecules and larger protein biologics^1,2^. Their ability to form multiple contacts across extended protein surfaces enables them to engage targets that are difficult to address with small molecules^3,4^. Compared with larger protein biologics, peptides are generally more amenable to chemical synthesis and site-specific modification, allowing their amino-acid sequences and chemical structures to be tailored to optimize biological activity and pharmacological properties^5^. However, susceptibility to proteolytic degradation and limited membrane permeability can restrict their therapeutic applications^6,7^. These limitations have motivated strategies to modify peptide chemistry and constrain peptide conformation, with the aim of improving stability and delivery while preserving or enhancing the molecular interactions required for target recognition^8,9^.

Cyclization is a widely used strategy as it may shield polar groups from solvent during permeation and reduce the conformational entropic penalty upon binding^10,11^. Chemically, cyclization can be achieved either by directly joining functional groups already present in the peptide or by introducing reactive residues and chemical linkers that create additional covalent constraints. For example, hydrocarbon stapling uses noncanonical amino acids bearing reactive side chains to stabilize α-helical conformations^12^, while three cysteine residues can be crosslinked through a central chemical scaffold to generate bicyclic peptides containing two constrained loops^13^. Noncanonical residues and small-molecule linkers therefore serve not only as chemical modifications but also as building blocks that define the connectivity and geometry of the resulting macrocycle. Understanding the coupling among cyclization chemistry, peptide conformation, and target recognition is therefore essential for the rational design of cyclic peptide therapeutics.

Computational modeling has been essential to investigate the structures and interactions of cyclic peptides, traditionally through force field-based conformational sampling^9,14,15^. The emergence of AlphaFold2 (AF2) and AlphaFold-Multimer (AFM) has greatly advanced the prediction of protein and protein complex structures^16,17^, but peptide-protein complexes remain challenging because short peptide sequences contain limited information for identifying homologues and extracting reliable coevolutionary signals^18–20^. Furthermore, AF2 and AFM cannot handle chemical modification, and cyclic peptides introduce an additional difficulty: their structures are defined not only by amino acid sequence but also by the covalent constraints that close the ring.

A particularly elegant solution was introduced by modifying the relative positional encoding in AF2 to account for the cyclic sequence connectivity^21^. This encoding tells the model how far apart residues lie along the sequence. In the cyclic offset scheme, the original linear sequence distance is replaced by a circular one, such that residues across a head-to-tail closure are treated as immediate sequence neighbors. This simple reformulation has since become the standard strategy for adapting AF-like models to cyclic peptide structure prediction and design^22–25^. However, cyclic positional encoding modifies only the residue-level positional relationship and does not explicitly specify which atoms form the closure bond. Cyclic offset thus operates at a coarse level by representing the terminal residues as close neighbors in the model representation, with no mechanism to enforce the precise cyclization chemistry or handle more complex ring topologies beyond head-to-tail closure.

AlphaFold 3 (AF3) creates new opportunities to address these requirements through its unified all-atom framework capable of jointly modeling complexes containing proteins, nucleic acids, small molecules, and modified residues^26^. In principle, a cyclic peptide can be represented in AF3 as an “oversized ligand” using a SMILES string, which explicitly describes its constituent atoms, topological connectivity, and, when specified, stereochemistry. Yet a cyclic peptide is not simply a large small molecule. Its amino acid sequence and peptide backbone impose residue-specific conformational preferences and can give rise to transient secondary-structure elements that strongly influence its conformations and interactions. Representing the entire cyclic peptide with atom-level rather than residue-level tokens in AF3 may therefore forgo structural priors extensively learned from proteins. To our knowledge, the performance of directly representing cyclic peptides as SMILES-defined molecular entities in AF3 for modeling target recognition remains unexplored.

In this work, we systematically evaluate five training-free AF3 strategies for predicting protein–cyclic peptide complex structures. These include the default amino acid sequence representation (*Naive*), a SMILES-defined molecular representation (*SMILES*), cyclic relative positional encoding (*Cyclic Offset*), and two strategies developed here, *Cyclic Template* and *Cyclic Bond*. The latter two differ from the other strategies in their input design, aiming to reconcile explicit cyclization chemistry with peptide-specific structural priors, with the integration occurring either outside or within the AF3 inference pipeline. We benchmark these approaches on a curated dataset of 40 experimentally determined complex structures released after the AF3 training cutoff, spanning diverse cyclization chemistries and extending substantially beyond head-to-tail cyclic peptides. By evaluating the structural accuracy of cyclic peptides and protein-peptide complexes, we examine how different representations of cyclization influence peptide conformation and whether improved modeling of the macrocycle translates into more accurate prediction of target recognition. Together, our results clarify the capabilities and limitations of AF3-based cyclic peptide modeling and provide insights into structure-based design of cyclic peptide therapeutics.

## Results

### Curation of the benchmark dataset and implementation of cyclization modeling strategies

We curated *cp40*, a dataset comprising 40 experimentally resolved protein–cyclic peptide complex structures released after the AF3 training cutoff of September 30, 2021 (Table S1). During curation, we retained complexes with complete atomic coordinates and manually excluded cases involving multi-interface or multi-target peptide interactions, thereby focusing the benchmark on cyclic peptide recognition by a single target. Based on the locations of the cyclization sites, the atoms forming the closure bonds, and the involvement of chemical linkers, we classified the peptides into four categories: head-to-tail backbone cyclization (Head[bb]–Tail[bb]), side-chain-to-backbone cyclization (Mid[sc]–Head/Tail[bb]), side-chain-to-side-chain cyclization (Mid[sc]–Mid[sc]), and linker-mediated cyclization (Linker). The Mid[sc]–Mid[sc] category included stapled α-helical peptides, or helicons. For classification purposes, ACE-containing closures were also assigned to this category, with ACE treated as part of the peptide rather than as a separate linker. Peptides cyclized through rigid chemical scaffolds were assigned to the linker-mediated category; the chemical structures of these linkers are provided in Table S2. Notably, only three of the 40 complexes identified in this survey exhibited head-to-tail closure, highlighting the diversity of cyclization chemistries among recently characterized protein-binding cyclic peptides (Fig. S1).

We evaluated five strategies on *cp40* that differ in whether and how cyclization information is incorporated (Figure 1). The baseline *Naive* and *SMILES* strategies model the cyclic peptide as an amino acid sequence or a small-molecule ligand in the standard AF3 inference pipeline, respectively. *Cyclic Offset* retains the polymer representation while replacing linear positional encodings with cyclic positional encodings. This encoding treats the entire sequence as cyclic, irrespective of the actual cyclization sites or ring topology. The limitations of these approaches in our benchmark motivated the development of two additional strategies: *Cyclic Template* and *Cyclic Bond*, which incorporate cyclization information through structural templates and explicit covalent connectivity, respectively.

**Figure 1.**
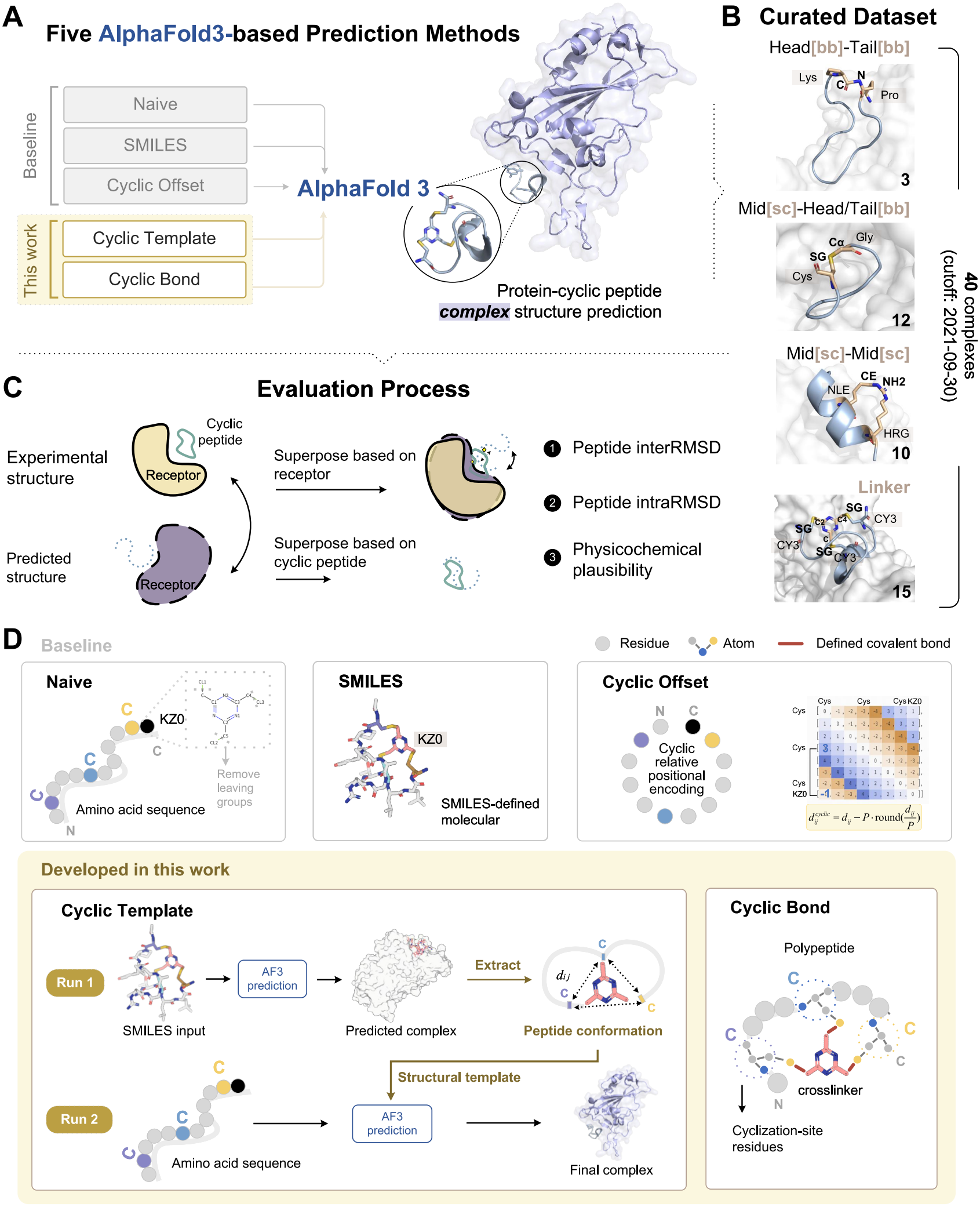
Schematic of AlphaFold3-based strategies for protein–cyclic peptide complex structure prediction. (A) Three baseline strategies (*Naive*, *SMILES*, *Cyclic Offset*) and two strategies developed in this work (*Cyclic Template* and *Cyclic Bond*) were evaluated on the benchmark dataset (B) Curation of benchmark dataset *cp40*, comprising 40 experimentally determined protein–cyclic peptide complex structures released after the AF3 training cutoff of September 30, 2021. Cyclic peptides were categorized into four categories: head-to-tail backbone cyclization (Head[bb]–Tail[bb]), side-chain-to-backbone cyclization (Mid[sc]–Head/Tail[bb]), side-chain-to-side-chain cyclization (Mid[sc]–Mid[sc]), and linker-mediated cyclization (Linker). Representative cyclization-site residues and crosslinkers are shown, with covalently linked atoms annotated. (C) Schematic of the evaluation workflow. Predicted structures (purple and blue, dashed outlines) were compared with experimental structures (yellow and green) using receptor-aligned and cyclic peptide-aligned superposition schemes The evaluation covers the structural accuracy (interRMSD and intraRMSD), and the chemical and physical plausibility of the cyclic peptide conformation. (D) Details of five cyclization modeling strategies. The example shown is a bicyclic peptide with linker-mediated cyclization, in which three cysteines are covalently linked by the KZ0 scaffold to form two peptide loops. *Naive* models the cyclic peptide as an amino acid sequence (grey balls), with noncanonical residues and chemical linker specified by Chemical Component Dictionary (CCD) identifiers. *SMILES* models the peptide as a small-molecule ligand. *Cyclic Offset* retains the polymer representation while replacing linear positional encodings with cyclic positional encodings. *Cyclic Template* incorporates cyclization information through structural templates. *Cyclic Bonds* uses a hybrid input representation. Cyclization-site residues and crosslinkers are encoded at the atom level, while the remaining peptide retains its residue-level polymer representation. The required covalent linkages (red) are specified explicitly as bonded atom pairs.

*Cyclic Template* first predicts the protein–cyclic peptide complex using the *SMILES* strategy. The predicted peptide conformation is then extracted and supplied as the structural template for a second AF3 prediction in which the peptide retains its polymer representation. Given AF3’s flattened atom-level tokenization of noncanonical and modified residues, template features are constructed using Cβ atoms where available, Cα atoms for glycine residues, and the first valid atom for noncanonical residues lacking both. We expect this two-stage strategy to transfer conformational information from the SMILES-based prediction into a prediction that retains the peptide’s amino-acid representation. The template provides structural guidance for the peptide conformation but does not explicitly specify the atom pairs that form the cyclization bonds.

*Cyclic Bond* introduces cyclization information directly through explicit covalent connectivity. To address the technical challenge that the standard AF3 input interface does not support user-defined covalent bonds within polymer entities, we designed a hybrid input representation in which cyclization-site residues and any crosslinkers are encoded as ligand-like chemical components, while the remaining peptide retains its polymer representation. The required covalent linkages are then specified explicitly as bonded atom pairs. This strategy describes the chemistry of the cyclization sites at the atomic level while preserving as much of the peptide’s amino-acid sequence context as possible.

### Accuracy of cyclic peptide-protein docking

We evaluated the intermolecular modeling performance of these strategies using receptor-aligned cyclic peptide all-atom RMSD (interRMSD), positional error (centroid distance), and orientational error (rotational angle). For interRMSD, the predicted and experimental structures of target proteins were superposed, and the RMSD was calculated across all heavy atoms of the cyclic peptide. This metric serves as a general measure of cyclic peptide docking accuracy, as a low interRMSD can only be achieved with simultaneous agreement in binding-site placement, receptor-relative orientation, and internal peptide conformation.

Performance varied across cyclization modes (Fig. 2A). For head-to-tail peptides, *Cyclic Offset* and *Cyclic Bond* achieved similar mean interRMSD values of 3.40 and 3.38 Å, respectively, compared with 6.12 Å for *Naive*. For the Mid[sc]–Mid[sc] class, which includes stapled peptides and ACE-containing closures, *Cyclic Bond* yielded a mean RMSD of 7.94 Å, compared with 8.54 Å for *Cyclic Offset* and 11.28 Å for *Naive*. For linker-mediated peptides, *Cyclic Template* achieved the lowest mean RMSD of 7.45 Å, compared with 9.27 Å for *Naive*. By contrast, all strategies showed substantial errors for Mid[sc]–Head/Tail[bb] peptides, with mean interRMSDs ranging from 12.54 to 15.67 Å. The cumulative distributions of all-atom interRMSD provided a complementary comparison of complex recovery across *cp40* (Fig. 2D). At an RMSD cutoff of 2.5 Å, *Cyclic Bond* and *Cyclic Template* achieved the highest recovery rate of 20% each (8/40), followed by *Naive* at 17.5% (7/40), *Cyclic Offset* at 15% (6/40), and *SMILES* at 5% (2/40). The relative rankings changed with the RMSD threshold, but the four strategies retaining amino-acid information showed broadly similar cumulative distributions, whereas *SMILES* generally recovered fewer complexes. The larger separation between these approaches and *SMILES* suggests that retaining peptide-level information is important for recovering protein-bound peptide structures, such that treating cyclic peptides solely as small-molecule ligands significantly compromised modeling accuracy.

**Figure 2.**
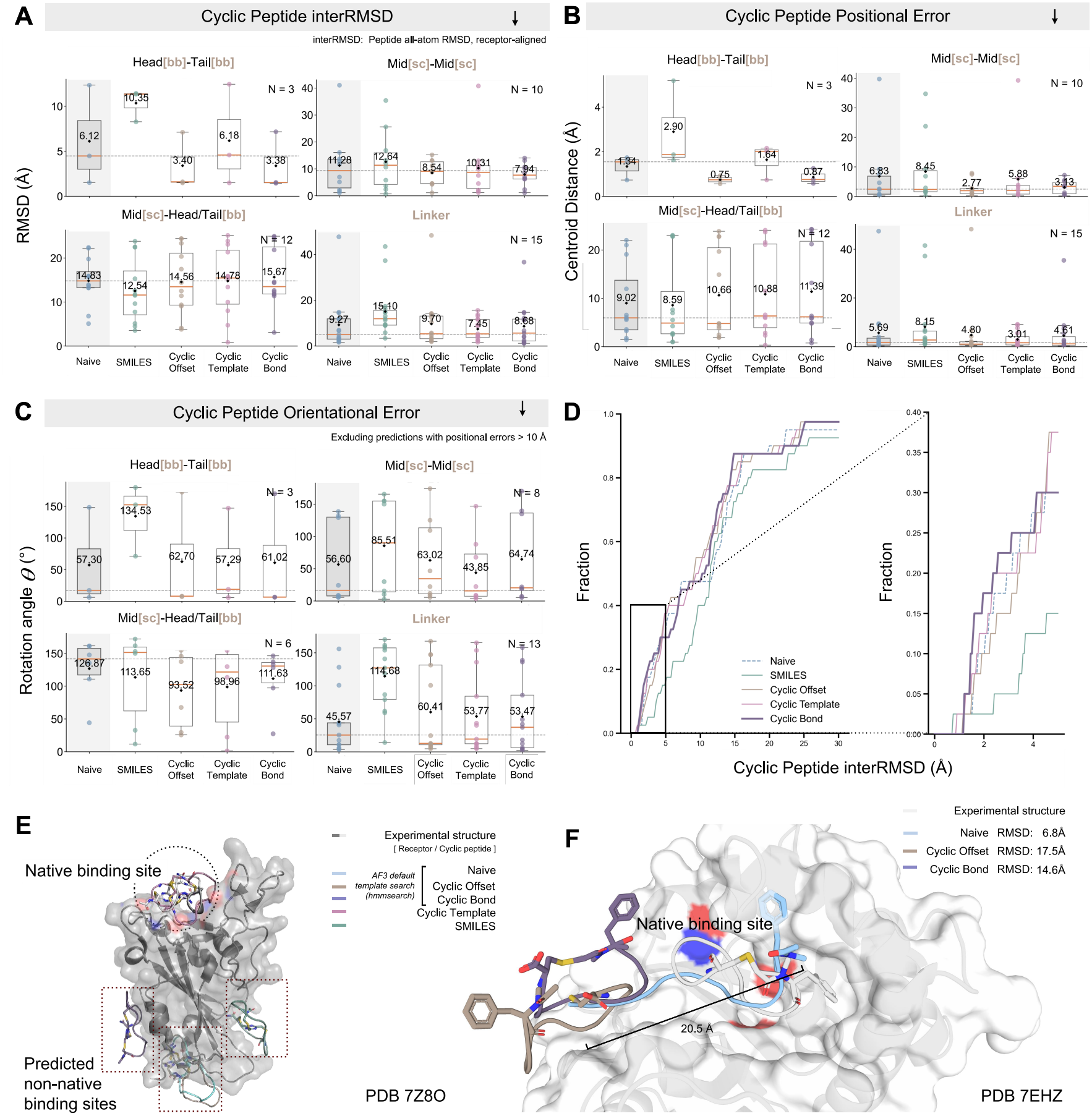
Evaluation of cyclic peptide-protein docking. (A) Receptor-aligned cyclic peptide all-atom RMSD (interRMSD, Å) across cyclization categories and modeling strategies. Predicted and experimental receptors were superposed, and the RMSD was calculated across all peptide heavy atoms. Lower interRMSD indicates higher docking accuracy. Box plots show medians and interquartile ranges, with individual data points overlaid. Annotated values denote means, dashed lines mark medians of *Naive* baseline, and *N* is the number of evaluated peptides in each cyclization category. (B) Cyclic peptide positional error, quantified by the centroid distance (Å) between peptides after receptor superposition. Lower centroid distance indicates more accurate binding-site placement. (C) Cyclic peptide orientational error, quantified using the rotation angle *θ*(°) derived from the optimal Kabsch alignment rotation matrix *R*. Smaller angles indicate closer agreement in receptor-relative peptide orientation. *N* indicates the number of peptides remaining after excluding predictions with severe positional failure (centroid distance >10 Å). (D) Cumulative distribution of all-atom interRMSD. For each RMSD threshold on the x-axis, the y-axis shows the fraction of predictions with RMSD less than or equal to that threshold. Higher curves indicate better structural accuracy. (E) Structural comparison of a linker-mediated bicyclic peptide bound to the SARS-CoV-2 spike receptor-binding domain (PDB ID: 7Z8O; surface), showing the crystal peptide in white and receptor-aligned peptide predictions in color. (F) Structural comparison of a Mid[sc]–Head/Tail[bb] cyclic peptide–protein complex (PDB ID: 7EHZ). In the *Naive* prediction (blue), the Cα distance between the N-terminal GLY and C-terminal CYS is 20.5 Å, compared with approximately 3.4 Å in the crystal structure (white).

The large interRMSD errors, particularly for the Mid[sc]–Head/Tail[bb] class, raised the question of whether peptides were being placed at the correct binding sites. Positional error, measured as peptide centroid distance after receptor alignment, closely followed the trends in interRMSD, which suggests that binding-site misplacement is a major contributor to large errors (Fig. 2B). *SMILES* showed substantial placement errors, particularly for Mid[sc]–Mid[sc] and linker-mediated peptides. The potential benefit of the self-consistent template introduced by *Cyclic Template* was illustrated by the bicyclic peptide bound to the SARS-CoV-2 spike receptor-binding domain (PDB ID: 7Z8O; Fig. 2E)^27^. Its three cysteines are covalently linked by the KZ0 scaffold to form two peptide loops. *Naive*, *Cyclic Offset*, and *Cyclic Bond*, which used templates retrieved by the default AF3 search workflow, placed the peptide at completely incorrect sites, whereas *Cyclic Template* recovered the native binding site. However, this benefit did not extend to a consistent improvement in binding-site placement across *cp40*.

Three Mid[sc]–Head/Tail[bb] complexes containing cyclic inhibitors of human KRAS provided an opportunity to examine whether additional information about the receptor’s chemical environment could improve peptide placement (PDB IDs: 7YUZ, 7YV1, and 8JJS; Fig. S3). Their experimental structures contain inactive, GDP-bound KRAS, with GDP occupying the conserved nucleotide-binding pocket and the peptides binding to a distinct, shallow protein surface. In predictions lacking GDP, the peptides were substantially displaced from the native site. Adding GDP allowed AF3 to place GDP in the nucleotide-binding pocket and recover the associated conformational change in the switch region. Peptide placement nevertheless remained incorrect: the cyclic peptides now occupied other shallow surfaces that resembled the native interface geometrically but were less hydrophobic. These results illustrate how including receptor-associated chemical components can help establish pocket occupancy and the relevant receptor conformation. This additional context, however, was insufficient to distinguish the native peptide-binding interface from geometrically similar shallow surfaces in the case of KRAS.

Small positional errors did not necessarily translate into accurate docking poses. For example, head-to-tail peptides modeled by *SMILES* had a mean centroid distance of 2.90 Å but a mean interRMSD of 10.35 Å (Fig. 2A, B), indicating that proximity to the native binding site alone was insufficient to recover the experimental pose. We therefore examined receptor-relative peptide orientation after excluding predictions with positional errors greater than 10 Å. Orientational error was quantified using the rotation angle θ derived from the optimal peptide alignment rotation matrix, with smaller angles indicating closer agreement with the native orientation (Fig. 2C and Fig. S4). For most predictions substantial orientational errors were observed, including errors approaching 180° across cyclization classes, suggesting that even within the correct pocket it is often difficult for AF3 to establish the correct interaction pattern. *Cyclic Template* showed a clear advantage for Mid[sc]–Mid[sc] peptides, with a mean rotational error of 43.85°, compared with 63.02° for *Cyclic Offset* and 64.74° for *Cyclic Bond*. Although this advantage was not uniform across classes, the results suggest that self-consistent templates can help recover peptide orientation when deviations in binding-site placement are not severe.

The comparatively good interRMSD performance of *Naive* should be interpreted in light of the conformational freedom afforded by an unclosed peptide chain. Without the geometric constraints imposed by cyclization, the peptide can more easily accommodate a subset of residues near their native positions. This partial agreement can yield a moderate interRMSD, but at the cost of failing to recover the intended cyclic structure. This limitation is illustrated by the complex of human nicotinamide N-methyltransferase with a cyclic peptide (PDB ID: 7EHZ; Fig. 2F). *Naive* yielded a lower interRMSD (6.8 Å) than *Cyclic Offset* (17.5 Å) or *Cyclic Bond* (14.6 Å) because part of its linear peptide overlapped the native binding pocket, despite its failure to reproduce the expected macrocyclic topology. Thus, similar interRMSD values do not necessarily imply comparable recovery of the intended cyclic peptide structure. We therefore next assessed peptide conformation and cyclization-bond recovery separately.

### Accuracy of Cyclic Peptide Conformation and Topology

To evaluate peptide conformation independently of receptor-relative placement, we calculated all-atom RMSD after Kabsch alignment of the predicted and experimental peptide structures (intraRMSD; Fig. 3A). *Cyclic Bond* achieved the lowest mean intraRMSD in three of the four cyclization classes, although the magnitude of improvement varied. For head-to-tail peptides, *Cyclic Bond* and *Cyclic Offset* yielded similar mean intraRMSDs of 2.72 and 2.79 Å, respectively, compared with 3.70 Å for *Naive*. The largest improvement over *Naive* occurred for Mid[sc]–Head/Tail[bb] peptides, for which *Cyclic Bond* reduced the mean intraRMSD from 7.36 to 4.96 Å. For linker-mediated peptides, the difference between *Cyclic Bond* and *Naive* was smaller, at 4.03 versus 4.27 Å, whereas *SMILES* yielded a mean intraRMSD of 5.63 Å. For Mid[sc]–Mid[sc] peptides, however, *Cyclic Template* performed best, with a mean intraRMSD of 4.94 Å, compared with 5.91 Å for *Cyclic Bond*. Across *cp40*, the cumulative distributions showed an advantage for *Cyclic Bond* over much of the low-RMSD range, although the curves crossed as the threshold increased (Fig. S5). Using 2.5 Å as the intraRMSD cutoff, the recovery rate of *Cyclic Bond* was 25% (10/40).

**Figure 3.**
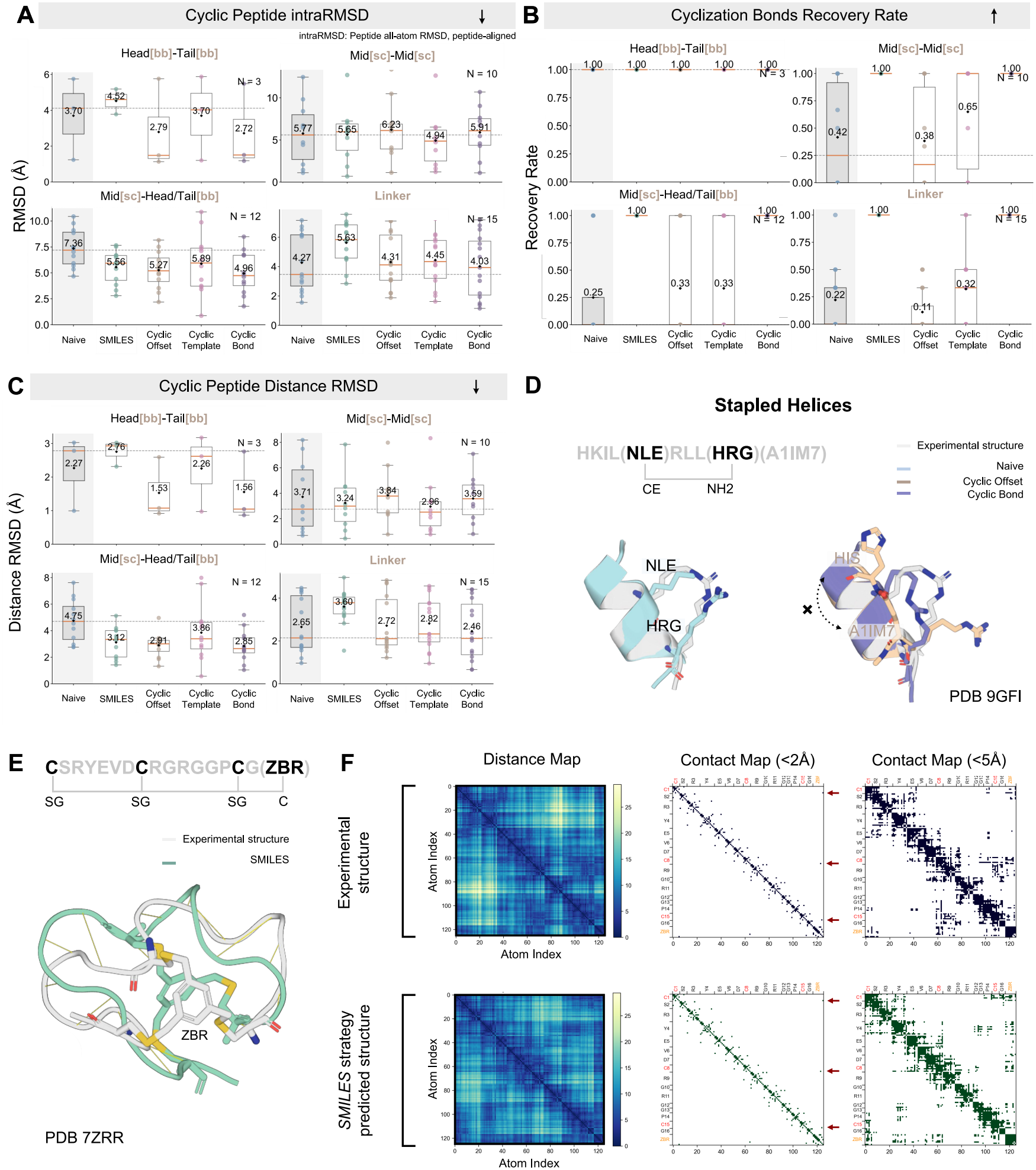
Evaluation of cyclic peptide conformation and topology. (A) All-atom RMSD after Kabsch alignment of the predicted and experimental peptide structures (intraRMSD, Å) across cyclization categories and modeling strategies. (B) Recovery rate of cyclization bonds, evaluated by whether the atom pairs distance satisfies the bond-length criterion in the Methods. Higher values indicate more accurate cyclization connectivity. (C) Distance RMSD (dRMSD, Å), calculated as the root-mean-square difference between corresponding intrapeptide atom-pair distances in the predicted and experimental structures. Lower dRMSD reflects better geometric consistency. (D) Conformational comparison of a stapled helical 10-mer (PDB ID: 9GFI, side-chain to side-chain cyclization). The covalently linked atoms of cyclization-site residues or crosslinkers are annotated below the peptide sequence. (E) Conformational comparison of a linker-mediated bicyclic peptide (PDB ID: 7ZRR). (F) Pairwise distance maps and binary contact maps of 7ZRR, derived from the experimental structure (top row) and the *SMILES* predicted structure (bottom row). The cyclic peptide contains 126 atoms, yielding a 126 × 126 matrix with atom indices and corresponding residues or crosslinkers annotated along axes. Color intensity in the distance maps indicates pairwise interatomic distances. Contact maps are generated from the same distance matrices using distance cutoffs of 2 Å and 5 Å, respectively, with contacts represented as binary values. Arrows denote off-diagonal covalent connectivity beyond intra-residue and sequentially adjacent residue pairs.

We separately assessed recovery of the intended cyclization bonds by evaluating whether the corresponding atom pairs satisfied the bond-length criterion defined in the Methods (Fig. 3B; Fig. S2B). All five strategies achieved a mean recovery rate of 1.0 for head-to-tail backbone cyclization. We note that in these cases for the *Naive* baseline, removing the terminal OXT atom allowed AF3 to form the correct head-to-tail bond, whereas retaining it prevented closure. Beyond head-to-tail closure, the strategies differed substantially. *SMILES* and *Cyclic Bond* achieved recovery rates of 1.00 across all cyclization classes. For the three non-head-to-tail classes, mean recovery rates ranged from 0.22 to 0.42 for *Naive*, 0.11 to 0.38 for *Cyclic Offset*, and 0.32 to 0.65 for *Cyclic Template*. The circular positional encoding in *Cyclic Offset* is often not compatible with a variety of cyclization patterns with diverse closure chemistry. Meanwhile, structural template guidance in the second prediction significantly improved bond recovery over *Naive* and *Cyclic Offset*, although the cyclization linkages explicitly recovered in the first prediction cannot always be preserved.

The distinction between backbone conformation and cyclization-bond recovery was illustrated by a stapled helical 10-mer (PDB ID: 9GFI; Fig. 3D)^28^. This peptide contains three non-natural amino acids and is cyclized through a guanidinium linkage between the side chains of norleucine (NLE) and L-homoarginine (HRG), providing an additional constraint on its α-helical conformation. *Cyclic Offset* incorrectly enforced cyclization between the N-terminal HIS and the C-terminal C-methylamino-glutamic acid (A1IM7), and this incorrect topology yielded the largest intraRMSD (4.11 Å) among the five strategies. *Naive* recovered the well-defined helical conformation and achieved the lowest intraRMSD (1.46 Å). However, closer inspection showed that the NLE carbon and HRG nitrogen atoms that should form the crosslink were separated by 4.2 Å, compared with the expected bond length of approximately 1.5 Å, indicating that the intended bond was not formed (Fig. 3D). *Cyclic Template* produced a result similar to *Naive*, consistent with template guidance acting through residue-level features such as binned Cβ–Cβ distances. This coarse resolution can capture the overall helical conformation but fail to preserve the precise arrangement of side-chain atoms required to form the NLE–HRG linkage. In contrast, *Cyclic Bond* recovered the intended cyclization linkage while closely reproducing the peptide conformation and docking pose, with an intraRMSD of 2.31 Å and an interRMSD of 2.33 Å.

To complement intraRMSD and bond recovery, we calculated distance RMSD (dRMSD), defined as the root-mean-square difference between corresponding intrapeptide atom-pair distances in the predicted and experimental structures (Fig. 3C). While bond recovery evaluates the specific atom pairs forming the intended cyclization bonds, dRMSD considers all intrapeptide atom pairs, providing an alignment-independent measure of peptide geometry. Although *SMILES* and *Cyclic Bond* both achieved complete cyclization-bond recovery, *SMILES* yielded the highest mean dRMSD (3.60 Å) among the five strategies for linker-mediated peptides, compared with the lowest value (2.46 Å) for *Cyclic Bond*. This was consistent with their respective mean intraRMSDs of 5.63 and 4.03 Å, indicating that accurate recovery of the individual closure bonds does not necessarily extend to the overall internal geometry of these peptides.

This distinction was illustrated by a linker-mediated bicyclic peptide (PDB ID: 7ZRR; Fig. 3E). *SMILES* preserved the ZBR-mediated connections among the three cysteine residues, but the peptide loops adopted different conformations and relative positions from those in the experimental structure, yielding a dRMSD of 4.11 Å. The 2 Å contact maps were identical, as the only non-diagonal features were those representing covalent connectivity. However, the 5 Å contact maps showed substantial loss of native contacts and formation of non-native contacts (Fig. 3F). These discrepancies, also evident in the continuous distance maps, revealed altered intrapeptide packing despite preservation of the correct peptide topology. These results highlight the substantial internal conformational freedom that can remain despite cyclization and suggest that retaining the amino-acid representation helps AF3 select accurate conformations from the available conformational space by drawing on learned residue-level structural priors.

### Analysis of Cyclic Peptide Conformational Space

To examine the intrinsic backbone conformational preferences associated with cyclic peptides, we compared the Ramachandran distributions of a general protein reference with those of the experimental peptides in the *cp40* dataset (Fig. S6). The overall distributions were similar, with most *cp40* residues occupying the principal αR, β/PPII, and αL regions observed in proteins, although the cyclic peptide distributions were broader. The αL population was shifted toward ψ values near zero, consistent with turn geometries that help accommodate cyclization. Among the five strategies, the *Naive*, *Cyclic Offset*, *Cyclic Template*, and *Cyclic Bond* strategies produced *φ*/*ψ* distributions that closely matched the experimental reference, with dense populations concentrated within the major allowed regions (Fig. 4). In contrast, structures generated with *SMILES* displayed a substantially more dispersed distribution, with noticeably more outlier residues. These results suggest that retaining the amino-acid representation helps preserve the backbone conformational preferences of cyclic peptides while accommodating their departures from the standard Ramachandran plot.

**Figure 4.**
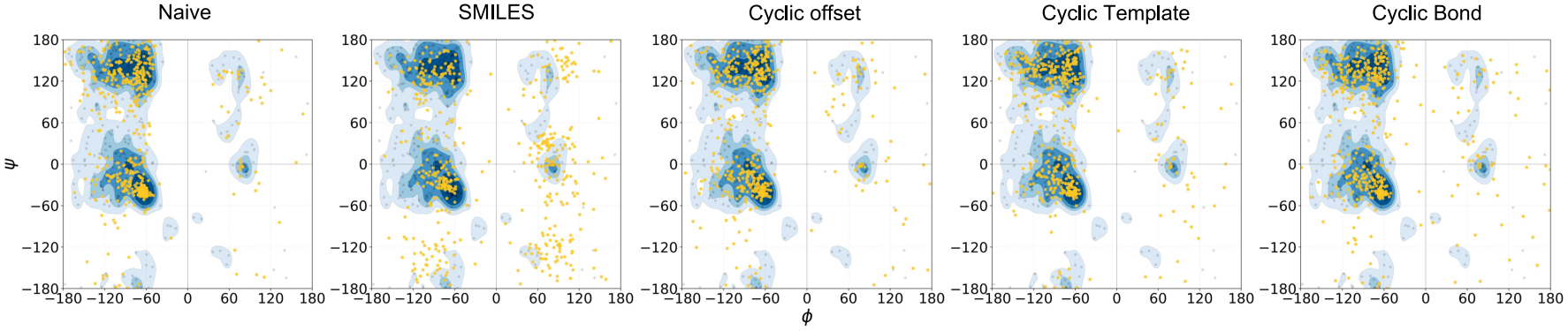
Ramachandran distributions of cyclic peptide. Blue density contours show the backbone dihedral angle (*φ*/*ψ*, °) distribution of experimentally cyclic peptides in the *cp40* dataset, while yellow points show those of cyclic peptide conformations predicted by five strategies.

We further examined the global conformational handedness of the predicted peptides through a mirror-image comparison. For each prediction, mirror-image coordinates were generated by reversing the sign of one Cartesian coordinate for every peptide atom while leaving the other two unchanged^29^. The original and reflected structures were independently superimposed on the experimental peptide conformation, and their all-atom and Cα RMSDs were compared (Fig. S7). *SMILES* produced more cases than *Naive* in which reflection reduced RMSD, with the same trend observed in both comparisons. In these cases, the predicted geometry more closely resembled the experimental conformation after reflection, suggesting discrepancies in overall conformational handedness, although in principle SMILES strings explicitly specify stereochemistry at individual centres.

Together with the Ramachandran analysis, these results indicate that cyclic peptides should not be modeled simply as large “small molecules” in AF3: accurate structure prediction benefits from retaining residue-level conformational preferences in addition to specifying atom-level chemical connectivity.

## Conclusion and Discussion

In this work, we developed two zero-shot strategies, *Cyclic Template* and *Cyclic Bond*, and systematically compared five approaches to protein–cyclic peptide modeling within AF3. While recent studies have compared different co-folding engines and models^30,31^, here we examine how different molecular representations and inference workflows affect the predictions of the same DL model. The two new strategies combine chemical and residue-level information in different ways: through successive predictions in *Cyclic Template*, or directly through a hybrid input representation in *Cyclic Bond*. Their evaluation on *cp40*, which comprises post-cutoff complexes spanning diverse cyclization chemistries, addresses both how cyclization can be represented in AF3 and whether recovering the intended cyclic framework is sufficient to predict peptide conformation and target recognition.

A central finding is that correct cyclization does not uniquely determine peptide conformation. In the 7ZRR example, *SMILES* recovered the connections between the linker and all three cysteine residues, yet the two loops adopted incorrect conformations and relative positions. The identical 2 Å contact maps and markedly different 5 Å contact maps make this distinction explicit: short-range connectivity was preserved while longer-range intrapeptide packing was not. Covalent closure constrains particular atom pairs but leaves the intervening backbone torsions and their collective arrangement incompletely determined. Conversely, the 9GFI example illustrates how a well-recovered helical conformation can coexist with failure to form the intended side-chain linkage. These examples show that chemical closure and conformational organization impose complementary requirements. Even topological constraints imposed by multiple rings do not eliminate the need to select an appropriate conformation from the remaining conformational space.

The molecular representation strongly influences how AF3 addresses this conformational sampling problem. Although a canonical SMILES string can unambiguously specify the peptide’s chemical composition, connectivity, and stereochemistry, using it as a direct input for AF3 leads to significantly less accurate predictions of cyclic peptide geometry. Analyses of local backbone *φ* / *ψ* distributions and global conformational handedness suggest that the principal conformational preferences encoded in proteins remain relevant, even when cyclization and chemical modification alter the structures that peptides can adopt. These observations argue against treating cyclic peptides simply with atom-level representation. Retaining their amino-acid organization appears to help AF3 use learned residue-level structural priors that are not equally effective when the entire peptide is represented as a ligand.

Among the evaluated strategies, *Cyclic Bond* also achieved complete recovery of the intended cyclization bonds. Its hybrid input design enables explicit covalent connectivity while preserving the residue representation of the remaining peptide as much as possible. It yielded the lowest mean interRMSD in two of the four classes and the lowest mean intraRMSD in three. This combination of reliable closure recovery and generally favorable conformational accuracy supports its recommendation as the preferred starting point for modeling chemically diverse cyclic peptides in AF3. The comparison also highlights the limitations of cyclic-offset positional encodings in accommodating the diverse cyclization chemistries found across the expanding landscape of functional cyclic peptides.

*Cyclic Template* provides a complementary approach and an informative test of transferring structural information between molecular representations. It achieved favorable conformational and orientational performance in several comparisons, including the lowest mean intraRMSD for Mid[sc]–Mid[sc] peptides. These results demonstrate that a peptide conformation generated through chemically explicit modeling can provide useful information for a subsequent prediction that retains amino-acid representation. However, the second prediction does not consistently preserve the original cyclization linkages, revealing the limits of conveying atomic connectivity through residue-level template features. Although evaluated here within AF3, these strategies are readily applicable to other co-folding models. In particular, template-mediated transfer could provide a way to combine complementary strengths of different models, using conformations generated by one engine to condition predictions by another. *Cyclic Template* may therefore be useful for exploring alternative peptide conformations and docking poses.

These findings also have implications for how cyclic peptide predictions should be evaluated. Receptor-aligned peptide RMSD combines errors in binding-site placement, orientation, and internal conformation and thus can be insufficient for interpreting differences between modeling strategies. In particular, an unclosed peptide can achieve a moderate interRMSD by placing a subset of residues near their native positions without satisfying the geometric restrictions imposed by cyclization. Conversely, complete bond recovery can coexist with incorrect loop packing, orientation, or binding-site placement. The joint analysis of interRMSD and bond recovery makes these differences explicit and illustrates the balance achieved by *Cyclic Bond* between structural agreement and recovery of the cyclization bonds (Fig. S8). At the current level of prediction accuracy, it is beneficial to retain separate measures of placement, orientation, internal conformation, and bond recovery in the evaluation. Joint interpretation of the corresponding metrics might be needed to establish whether a numerical improvement corresponds to a more faithful model of the specified cyclic peptide.

Cyclic peptide structure prediction is therefore far from solved. Despite complete cyclization-bond recovery, *Cyclic Bond* recovered only 25% of internal peptide conformations and 20% of docking poses at the respective stringent 2.5 Å intraRMSD and interRMSD cutoffs. The remaining errors indicate that specifying the cyclic topology leaves a substantial problem of conformational sampling with respect to the binding protein. One direction would be to modify the diffusion process to explore a broader range of combinations of peptide conformation and pose while maintaining the prescribed covalent constraints^32–34^. Physics-based approaches could complement or be integrated with this exploration, although force field parameters for modified residues and chemical linkers might need to be scrutinized. These potential developments could be combined with the present input strategies during inference. More broadly, the hybrid input scheme introduced here could also be applied for modeling isopeptide bonds in polyubiquitinated proteins and covalent protein drugs in complex with their targets^35,36^.

## Materials and methods

### AF3-based strategies for modeling protein–cyclic peptide complex structures

#### Naive

As the baseline AF3 protocol, the amino acid sequences of the receptor and the cyclic peptide were provided as polymer inputs. Given that short and non-canonical peptide sequences typically yield shallow multiple sequence alignments (MSAs) with noisy coevolutionary signals, MSA input was omitted for the cyclic peptide chain, while default AF3 template searching was retained^37^. Post-translational modifications, including user-defined chemical modifications arising from peptide cyclization, were specified using Chemical Component Dictionary (CCD) identifiers.

#### SMILES

Peptide cyclization chemistries, including atomic composition and covalent connectivity, are typically customized according to desired structural and functional requirements^38,39^ and are known a priori. Therefore, cyclic peptides were represented directly as SMILES strings rather than polymer sequences in this scheme. Explicit stereochemical annotations in the SMILES strings (e.g., @ chirality descriptors) were preserved to maintain the correct stereochemical configurations throughout modeling.

#### Cyclic Offset

We adapted the cyclic relative positional encoding scheme from AfCycDesign to protein–cyclic peptide complexes. In this setup, cyclic-offset positional encoding was applied selectively to the cyclic peptide chain, whereas the receptor chain retained AF3’s standard linear relative positional encoding.

#### Cyclic Template

Using the cyclic peptide conformation generated by the *SMILES* strategy as a custom single-chain template, we transferred its conformational information into a residue-based AF3 prediction. Because atom ordering in SMILES is inconsistent with the atom ordering of a peptide sequence, subgraph isomorphism mapping was applied to establish atom correspondence and generate aligned template coordinates. The resulting template features, including pairwise distances between C*β* atoms (or C*α* atoms for glycine and the first valid heavy atom for chemical linkers) and relative displacement unit vectors in local coordinate frames, were incorporated into the pair representation in AF3.

#### Cyclic Bond

Cyclization-site residues (or chemical linkers) were tokenized at the atomic level as ligand-like chemical components, while the remainder of the cyclic peptide retained its polymer representation. Covalent linkages between these cyclization-site components and the polymer chain were explicitly specified as bonded atom pairs (source and destination atoms) and appended to AF3’s internal bond table alongside native intra-chain and CCD-derived bonds. Encoding these covalent constraints into the pair representation guides the Diffusion Module during inference to generate covalently closed 3D conformations.

##### Metric

The complete evaluation pipeline is detailed in Fig. S2, with individual metrics described as follows.

For the calculation of interRMSD, predicted structures were superposed onto experimental structures based on the backbone atoms of the target protein. Docking accuracy of the cyclic peptides was evaluated using all-atom and Cα root-mean-square deviation (RMSD):

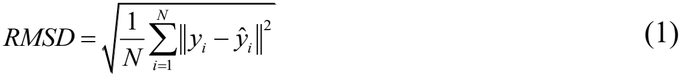

where*y_i_* and *ŷ_i_* denote the coordinates of the atom *i* in the experimental cyclic peptide structure and the predicted superposed cyclic peptide structure, respectively. *N*denotes the number of heavy atoms in the predicted cyclic peptide structure.

Internal conformational accuracy of the cyclic peptide (independent of its position and orientation relative to the target protein) was quantified by intraRMSD, computed over heavy atoms after optimal alignment of the predicted cyclic peptide onto the experimental peptide structure using the Kabsch algorithm.

Positional error was quantified by the Euclidean distance between the centroids (mean heavy-atom coordinates) of the experimental cyclic peptide and the receptor-superposed predicted cyclic peptide.

For predictions within 10 Å of the native centroid, orientational error was derived from the optimal rotation matrix *R* ∈ *SO*(3) obtained by Kabsch alignment of the receptor-superposed predicted peptide onto the experimental reference structure. The rotation angle *θ* was computed from the trace identity^40^:

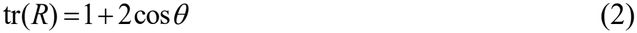

which yields

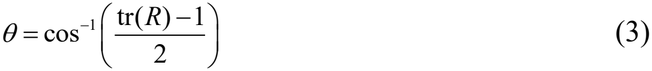

Since cos(*θ*) decreases monotonically on [0, *π*], maximizing tr(*R*) is equivalent to minimizing the rotational angle *θ*. The resulting angle *θ* ∈ [0, *π*] represents the minimum rotation required to align the predicted structure with the reference structure. Smaller values of *θ* therefore indicate better agreement in receptor-relative orientation between the two structures.

We also computed intrapeptide atom-pair distances in the experimental and predicted peptide structures in both binary (0/1) and continuous forms (*d_i_*_j_). In the binary analysis, atom pairs were considered bonded (value of 1) if their interatomic distances fell within a predefined tolerance of the corresponding reference bond lengths listed in Table S3; otherwise, they were considered not bonded (value of 0). The tolerance threshold was set at 0.5. Diagonal elements, intra-residue atom pairs, and adjacent canonical peptide C–N bonds were excluded from the analysis. The bond recovery rate was calculated as the fraction of covalent bonds in the experimental structure that were correctly recovered in the predicted structure:

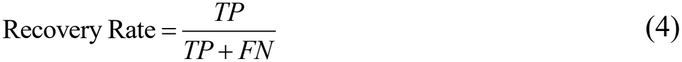

where TP denotes the number of atom pairs identified as bonded in both the experimental and predicted structures, and FN denotes the number of atom pairs bonded in the experimental structure but not identified as bonded in the prediction. A recovery rate of 1 indicates that all evaluated cyclization bonds satisfy the bond-length criterion. In addition, accuracy of intra-peptide interatomic distances was assessed using distance RMSD (dRMSD):

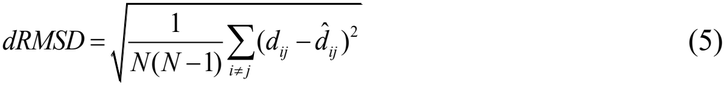

##### Calculation Details

Across all five modeling strategies, structure prediction was performed under identical inference settings: default AF3 MSA generation for the target, 5 recycles, and 5 output models. For each complex and strategy, the model with the highest AF3 ranking score among the five predictions was selected for subsequent analyses. Template searches were conducted using the default HMMsearch pipeline, except for the *Cyclic Template* strategy, which employed customized structural templates. Consistent with the original AF3 implementation, template retrieval was restricted to individual protein chains, as AF3 does not natively support multi-chain template features. All template hits were filtered by release date using the AF3 training cutoff of 2021-09-30.

Importantly, AF3 does not explicitly account for atom additions or removals caused by peptide cyclization reactions. Consequently, the atomic composition of experimentally resolved cyclic peptides may differ from the corresponding linear precursor sequences (e.g., PDB ID: 7Z8O). To address this issue, we provided customized CCD with manually specified atom types and bonding patterns to ensure consistency between the modeled cyclic peptide and the experimentally resolved chemical structure. This strategy also helped reduce ambiguity in bond assignment and steric clashes during AF3 inference.

## Acknowledgements

This work is supported by the National Natural Science Foundation of China (T2596084), the Shenzhen Medical Research Fund (B2404003), the Shandong Provincial Natural Science Foundation (ZR2024LZH009), the Yangtze River Delta Joint Sci-Tech Innovation and Research Projects (2023CSJZN0600), the State Key Laboratory of Gene Expression (SKLGE-ZX-2026003), and the Westlake Education Foundation. We thank the Westlake University Supercomputer Center for computational resources and related assistance.

## References

1. Scott, D.E., Bayly, A.R., Abell, C., and Skidmore, J. (2016). Small molecules, big targets: drug discovery faces the protein–protein interaction challenge. Nature Reviews Drug Discovery 15, 533–550

2. Fosgerau, K., and Hoffmann, T. (2015). Peptide therapeutics: current status and future directions. Drug Discovery Today 20, 122–128

3. Dai, S.A., Hu, Q., Gao, R., Blythe, E.E., Touhara, K.K., Peacock, H., Zhang, Z., Von Zastrow, M., Suga, H., and Shokat, K.M. (2022). State-selective modulation of heterotrimeric Gαs signaling with macrocyclic peptides. Cell 185, 3950–3965. e3925

4. Colas, K., Bindl, D., and Suga, H. (2024). Selection of nucleotide-encoded mass libraries of macrocyclic peptides for inaccessible drug targets. Chemical Reviews 124, 12213–12241

5. Rosson, E., Lux, F., David, L., Godfrin, Y., Tillement, O., and Thomas, E. (2025). Focus on therapeutic peptides and their delivery. International Journal of Pharmaceutics 675, 125555

6. Diao, L., and Meibohm, B. (2013). Pharmacokinetics and Pharmacokinetic– Pharmacodynamic Correlations of Therapeutic Peptides. Clinical Pharmacokinetics 52, 855–868

7. Dougherty, P.G., Sahni, A., and Pei, D. (2019). Understanding Cell Penetration of Cyclic Peptides. Chem Rev 119, 10241–10287

8. Chen, G., Zhao, K., Li, M., Zhang, Y., Li, T., Yuan, J., Lu, L., Valdiviezo, J., Liu, D., Polizzi, N.F., et al. (2025). Rapid clearance of achiral small-molecule drugs using de novo-designed proteins and their cyclic and mirror-image variants. Nature Biomedical Engineering 9, 1775–1787

9. Bhardwaj, G., O’connor, J., Rettie, S., Huang, Y.-H., Ramelot, T.A., Mulligan, V.K., Alpkilic, G.G., Palmer, J., Bera, A.K., Bick, M.J., et al. (2022). Accurate de novo design of membrane-traversing macrocycles. Cell 185, 3520–3532.e3526

10. Driggers, E.M., Hale, S.P., Lee, J., and Terrett, N.K. (2008). The exploration of macrocycles for drug discovery — an underexploited structural class. Nature Reviews Drug Discovery 7, 608–624

11. Garcia Jimenez, D., Poongavanam, V., and Kihlberg, J. (2023). Macrocycles in drug discovery─ learning from the past for the future. Journal of medicinal chemistry 66, 5377–5396

12. Phelan, J.C., Skelton, N.J., Braisted, A.C., and Mcdowell, R.S. (1997). A General Method for Constraining Short Peptides to an α-Helical Conformation. Journal of the American Chemical Society 119, 455–460

13. Heinis, C., Rutherford, T., Freund, S., and Winter, G. (2009). Phage-encoded combinatorial chemical libraries based on bicyclic peptides. Nature chemical biology 5, 502–507

14. Salveson, P.J., Moyer, A.P., Said, M.Y., Gӧkçe, G., Li, X., Kang, A., Nguyen, H., Bera, A.K., Levine, P.M., Bhardwaj, G., and Baker, D. (2024). Expansive discovery of chemically diverse structured macrocyclic oligoamides. Science 384, 420–428

15. Hosseinzadeh, P., Bhardwaj, G., Mulligan, V.K., Shortridge, M.D., Craven, T.W., Pardo-Avila, F., Rettie, S.A., Kim, D.E., Silva, D.-A., Ibrahim, Y.M., et al. (2017). Comprehensive computational design of ordered peptide macrocycles. Science 358, 1461–1466

16. Jumper, J., Evans, R., Pritzel, A., Green, T., Figurnov, M., Ronneberger, O., Tunyasuvunakool, K., Bates, R., Žídek, A., and Potapenko, A. (2021). Highly accurate protein structure prediction with AlphaFold. nature 596, 583–589

17. Evans, R., O’neill, M., Pritzel, A., Antropova, N., Senior, A., Green, T., Žídek, A., Bates, R., Blackwell, S., and Yim, J. (2021). Protein complex prediction with AlphaFold-Multimer. biorxiv, 2021.2010. 2004.463034

18. Chica, C., Labarga, A., Gould, C.M., López, R., and Gibson, T.J. (2008). A tree-based conservation scoring method for short linear motifs in multiple alignments of protein sequences. Bmc Bioinformatics 9, 229

19. Tsaban, T., Varga, J.K., Avraham, O., Ben-Aharon, Z., Khramushin, A., and Schueler-Furman, O. (2022). Harnessing protein folding neural networks for peptide–protein docking. Nature Communications 13, 176

20. Guan, L., and Keating, A.E. (2025). Training bias and sequence alignments shape protein–peptide docking by AlphaFold and related methods. Protein Science 34, e70331

21. Rettie, S.A., Campbell, K.V., Bera, A.K., Kang, A., Kozlov, S., Bueso, Y.F., De La Cruz, J., Ahlrichs, M., Cheng, S., Gerben, S.R., et al. (2025). Cyclic peptide structure prediction and design using AlphaFold2. Nature Communications 16, 4730

22. Passaro, S., Corso, G., Wohlwend, J., Reveiz, M., Thaler, S., Somnath, V.R., Getz, N., Portnoi, T., Roy, J., and Stark, H. (2025). Boltz-2: Towards accurate and efficient binding affinity prediction. BioRxiv,

23. Zhang, C., Zhang, C., Shang, T., Zhu, N., Wu, X., and Duan, H. (2024). HighFold: accurately predicting structures of cyclic peptides and complexes with head-to-tail and disulfide bridge constraints. Briefings in bioinformatics 25, bbae215

24. Mao, Q., Shang, T., Xu, W., Zhai, S., Zhang, C., Guo, J., Su, A., Li, C., and Duan, H. (2025). NCPepFold: Accurate prediction of noncanonical cyclic peptide structures via cyclization optimization with multigranular representation. Journal of Chemical Theory and Computation 21, 4979–4991

25. Cho, Y., Rangel, G., Bhardwaj, G., and Ovchinnikov, S. (2025). Protein Hunter: exploiting structure hallucination within diffusion for protein design. bioRxiv, 2025.2010. 2010.681530

26. Abramson, J., Adler, J., Dunger, J., Evans, R., Green, T., Pritzel, A., Ronneberger, O., Willmore, L., Ballard, A.J., and Bambrick, J. (2024). Accurate structure prediction of biomolecular interactions with AlphaFold 3. Nature 630, 493–500

27. Gaynor, K.U., Vaysburd, M., Harman, M.a.J., Albecka, A., Jeffrey, P., Beswick, P., Papa, G., Chen, L., Mallery, D., Mcguinness, B., et al. (2023). Multivalent bicyclic peptides are an effective antiviral modality that can potently inhibit SARS-CoV-2. Nature Communications 14, 3583

28. Perdriau, C., Luton, A., Zimmeter, K., Neuville, M., Saragaglia, C., Peluso-Iltis, C., Osz, J., Kauffmann, B., Collie, G.W., and Rochel, N. (2025). Guanidinium-Stapled Helical Peptides for Targeting Protein-Protein Interactions. Angewandte Chemie 137, e202416348

29. Bao, J., Xu, Y., and Huang, J. (2026). Into the Mirror: Assessing Force Field Compatibility across Nucleic Acid Chirality. Journal of Chemical Theory and Computation

30. Damjanovic, J., and Ochoa, R. (2026). Benchmarking AI-driven protocols for cyclic peptide conformer prediction and ranking. RSC Medicinal Chemistry 17, 5518–5530

31. Yang, Y., Wang, Z., Zhang, W., Zheng, H., and Zou, R. (2026). Evaluating cofolding methods for protein–macrocycle structure prediction. ChemRxiv 2026

32. Richman, D.D., Karaguesian, J., Suomivuori, C.-M., and Dror, R. (2026). Unlocking hidden biomolecular conformational landscapes in diffusion models at inference time. Advances in neural information processing systems 38, 167662– 167682

33. Maksymiuk, A., Duplessis, A., Bronstein, M., Tong, A., Duarte, F., and Ceylan, I.I. (2026). MacroGuide: Topological Guidance for Macrocycle Generation. arXiv preprint arXiv:2602.14977

34. Yan, Y., Song, Z., and Huang, J. (in press). AI for Protein Conformational Modeling: States, Ensembles, and Dynamics. Current Opinion in Structural Biology

35. Fábián, B., Stuke, J.F.M., Heinz, M., and Hummer, G. (2025). AlphaFold modeling of polyubiquitin complexes and covalently linked proteins. Cell Reports Physical Science 6, 102796

36. Fan, Q., Mei, J., Li, T., Zang, C., Li, M., Tang, J., Xu, Y., Yu, G., Liu, D., Chen, K., et al. (2026). A high-throughput selection system for fast-acting covalent protein drugs. Science 392, eadv3081

37. Liu, H., Song, Z., Zhang, Y., Wu, B., Chen, D., Zhou, Z., Zhang, H., Li, S., Feng, X., Huang, J., and Wang, H. (2025). De novo design of self-assembling peptides with antimicrobial activity guided by deep learning. Nature Materials 24, 1295– 1306

38. Chandramohan, A., Josien, H., Yuen, T.Y., Duggal, R., Spiegelberg, D., Yan, L., Juang, Y.-C.A., Ge, L., Aronica, P.G., and Kaan, H.Y.K. (2024). Design-rules for stapled peptides with in vivo activity and their application to Mdm2/X antagonists. Nature communications 15, 489

39. Li, X., Chen, S., Zhang, W.-D., and Hu, H.-G. (2020). Stapled helical peptides bearing different anchoring residues. Chemical reviews 120, 10079–10144

40. Kim, S., and Kim, M. (2023). Rotation Representations and Their Conversions. IEEE Access 11, 6682–6699

