## Supporting Information for "Closing the Loop: Enabling Cyclization in AlphaFold 3 for Protein–Cyclic Peptide Complex Modeling"

*Corresponding author: Jing Huang (huangjing@westlake.edu.cn)

### Supporting Tables

**Table S1.** Residue/linker composition of the cyclic peptides in the *cp40* dataset.

| PDB ID | Cyclization Mode | Sequence Length | Number of Canonical Amino Acids | Number of Non-canonical Amino Acids or Chemical Linker |
| --- | --- | --- | --- | --- |
| 7b4t | Head[bb]–Tail[bb] | 15 | 14 | 1 |
| 7b4w | Head[bb]–Tail[bb] | 15 | 14 | 1 |
| 9cdz | Head[bb]–Tail[bb] | 16 | 16 | 0 |
| 7egu | Mid[sc]–Head/Tail[bb] | 12 | 11 | 1 |
| 7ehz | Mid[sc]–Head/Tail[bb] | 9 | 5 | 4 |
| 7ei2 | Mid[sc]–Head/Tail[bb] | 9 | 5 | 4 |
| 7yuz | Mid[sc]–Head/Tail[bb] | 11 | 2 | 9 |
| 7yv1 | Mid[sc]–Head/Tail[bb] | 11 | 2 | 9 |
| 8cv4 | Mid[sc]–Head/Tail[bb] | 12 | 10 | 2 |
| 8cv5 | Mid[sc]–Head/Tail[bb] | 17 | 14 | 3 |
| 8cv6 | Mid[sc]–Head/Tail[bb] | 17 | 14 | 3 |
| 8cv7 | Mid[sc]–Head/Tail[bb] | 12 | 10 | 2 |
| 8dnq | Mid[sc]–Head/Tail[bb] | 15 | 13 | 2 |
| 8j3s | Mid[sc]–Head/Tail[bb] | 13 | 12 | 1 |
| 8jjs | Mid[sc]–Head/Tail[bb] | 11 | 2 | 9 |
| 7f7i | Mid[sc]–Mid[sc] | 12 | 11 | 1 |
| 7mso | Mid[sc]–Mid[sc] | 6 | 2 | 4 |
| 7tl8 | Mid[sc]–Mid[sc] | 14 | 12 | 2 |
| 7z4s | Mid[sc]–Mid[sc] | 13 | 11 | 2 |
| 8ebk | Mid[sc]–Mid[sc] | 16 | 12 | 4 |
| 8tor | Mid[sc]–Mid[sc] | 13 | 13 | 0 |
| 9bt6 | Mid[sc]–Mid[sc] | 13 | 13 | 0 |
| 9gfe | Mid[sc]–Mid[sc] | 10 | 8 | 2 |
| 9gfi | Mid[sc]–Mid[sc] | 10 | 7 | 3 |
| 8dvn | Mid[sc]–Mid[sc] | 32 | 32 | 0 |
| 7z8o | Linker | 14 | 9 | 5 |
| 7zl7 | Linker | 13 | 11 | 2 |
| 7zrr | Linker | 17 | 16 | 1 |
| 7zrt | Linker | 17 | 16 | 1 |
| 8aaa | Linker | 18 | 17 | 1 |
| 8b9p | Linker | 18 | 17 | 1 |
| 8bfw | Linker | 18 | 17 | 1 |
| 8bn1 | Linker | 18 | 16 | 2 |
| 8byj | Linker | 18 | 17 | 1 |

| PDB ID | Cyclization Mode | Sequence Length | Number of Canonical Amino Acids | Number of Non-canonical Amino Acids or Chemical Linker |
| --- | --- | --- | --- | --- |
| 8pkv | Linker | 11 | 10 | 1 |
| 8pkw | Linker | 11 | 9 | 2 |
| 8pkx | Linker | 11 | 9 | 2 |
| 8q1q | Linker | 13 | 12 | 1 |
| 8q1r | Linker | 10 | 9 | 1 |
| 8rtz | Linker | 15 | 14 | 1 |

**Table S2.** Chemical structures of the reacted small-molecule linkers in the *cp40* dataset.

| | | |
| --- | --- | --- |
| 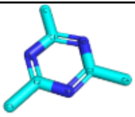 | 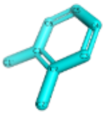 | 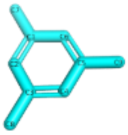 |
| KZ0 | OXE/ZK2 | ZBR |
| 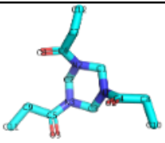 | 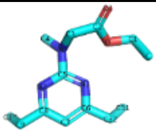 | 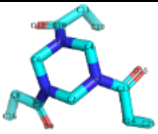 |
| LFI | IZS | 29N |

**Table S3.** Reference bond lengths used to identify covalent bonds at cyclization sites.

| Atom pair | Reference bond length (Å) |
| --- | --- |
| C–N | 1.33 |
| C–S | 1.82 |
| S–S | 2.05 |

### Supporting Figures

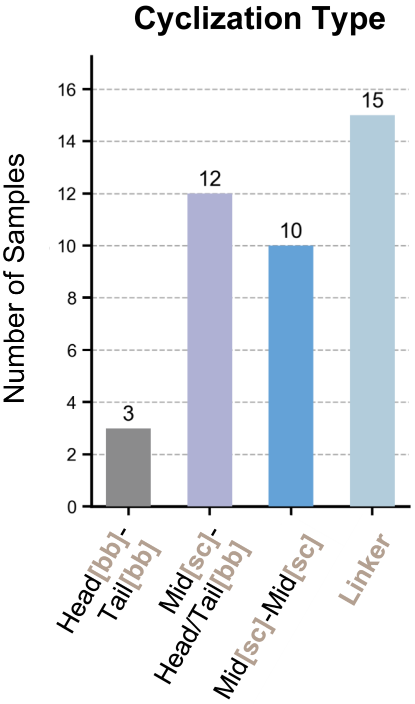


**Figure S1. Distribution of cyclization topologies in the *cp40* dataset.** *cp40* comprises 40 experimentally resolved protein–cyclic peptide complex structures categorized into four cyclization topologies: head-to-tail backbone cyclization (Head[bb]–Tail[bb], n = 3), side-chain to backbone cyclization (Mid[sc]–Head/Tail[bb], n =12), side-chain to side-chain cyclization (Mid[sc]–Mid[sc], n = 10), and linker-mediated cyclization (Linker, n = 15).

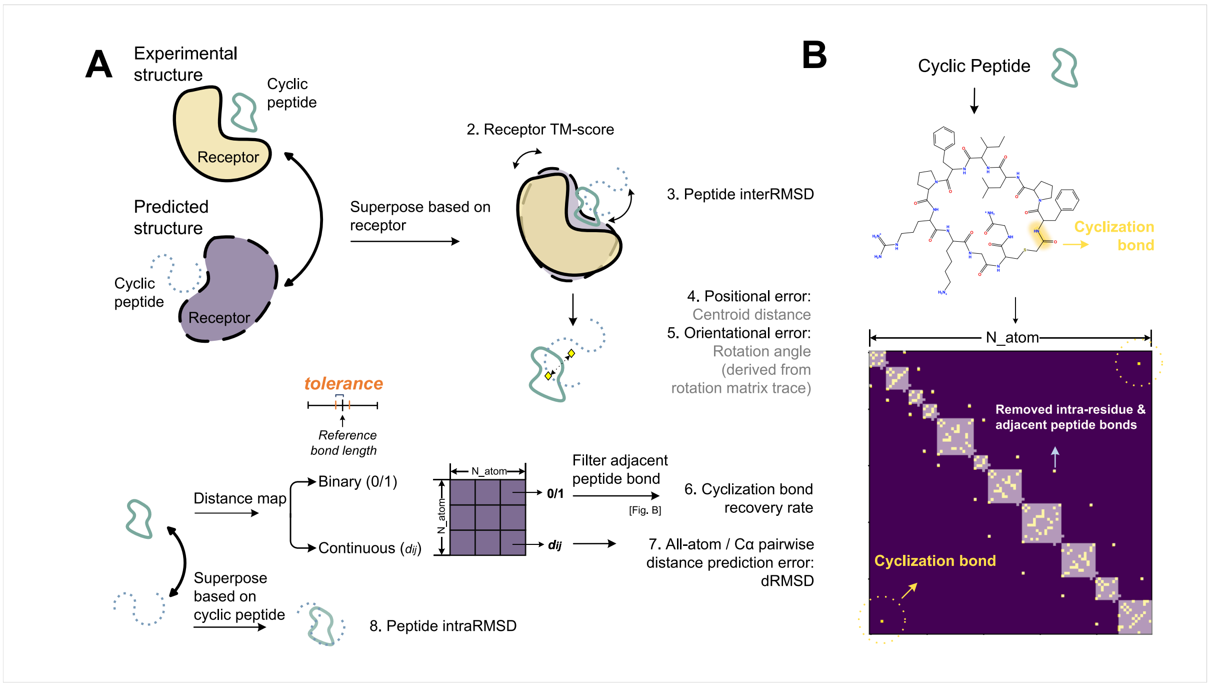


**Figure S2. Evaluation pipeline for protein–cyclic peptide modelling.**
(A) Predicted receptor–cyclic peptide complex structures were compared with experimental structures. Structural similarity of the receptor was assessed using the TM-score. Following receptor-based structural superposition, intermolecular accuracy was evaluated using the all-atom and Cα interRMSD of the cyclic peptide. Positional and orientational errors were further quantified by the centroid distance (Å) and the rotation angle (°). Intramolecular conformational accuracy was measured using intraRMSD after Kabsch alignment of the predicted and experimental cyclic peptide structures. All-atom distance maps were constructed for intrapeptide atom pairs in both binary (0/1) and continuous ($d_{ij}$) forms, with a tolerance threshold defined relative to the reference bond length. Cyclization bond prediction was evaluated using bond recovery rate, while pairwise distance prediction accuracy was assessed using distance RMSD. (B) Illustration of peptide bond filtering for cyclization evaluation. Diagonal elements, intra-residue atom pairs, and adjacent canonical peptide C–N bonds were excluded from the analysis.

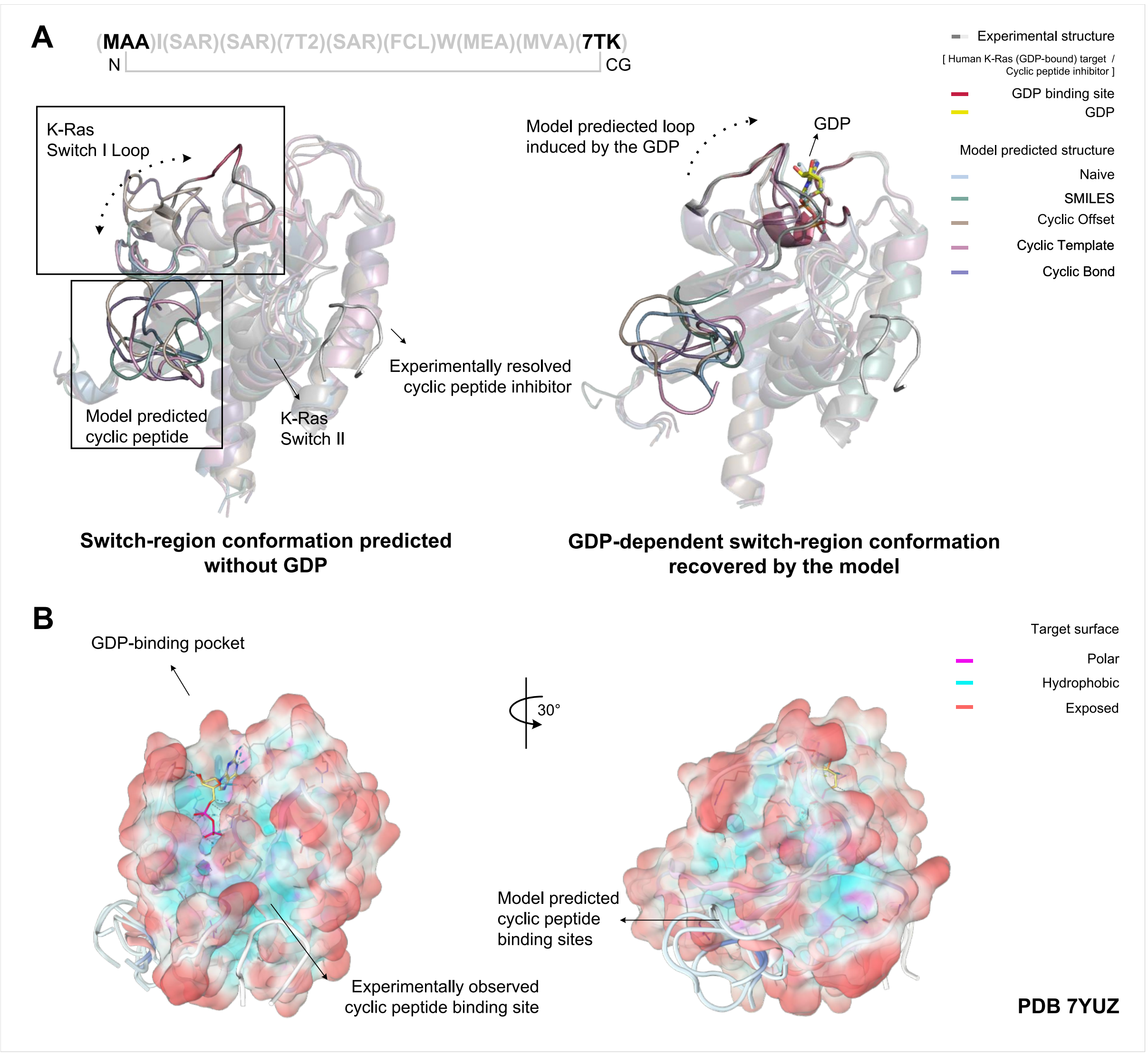



**Figure S3. Structural analysis of a cyclic peptide inhibitor targeting GDP bound human KRAS G12D.** The 7YUZ complex represents three KRAS G12D complexes with distinct cyclic peptide inhibitors (PDB IDs: 7YUZ, 7YV1, and 8JJS). (A) Superposition of the experimental complex and predictions from five modeling strategies generated without GDP (left) or with GDP included (right). Switch I, Switch II, GDP, and the experimental and predicted cyclic peptide poses are indicated. The peptide sequence and cyclization linkage are shown above. (B) KRAS surface views showing the GDP binding pocket and the experimental and predicted cyclic peptide binding sites.

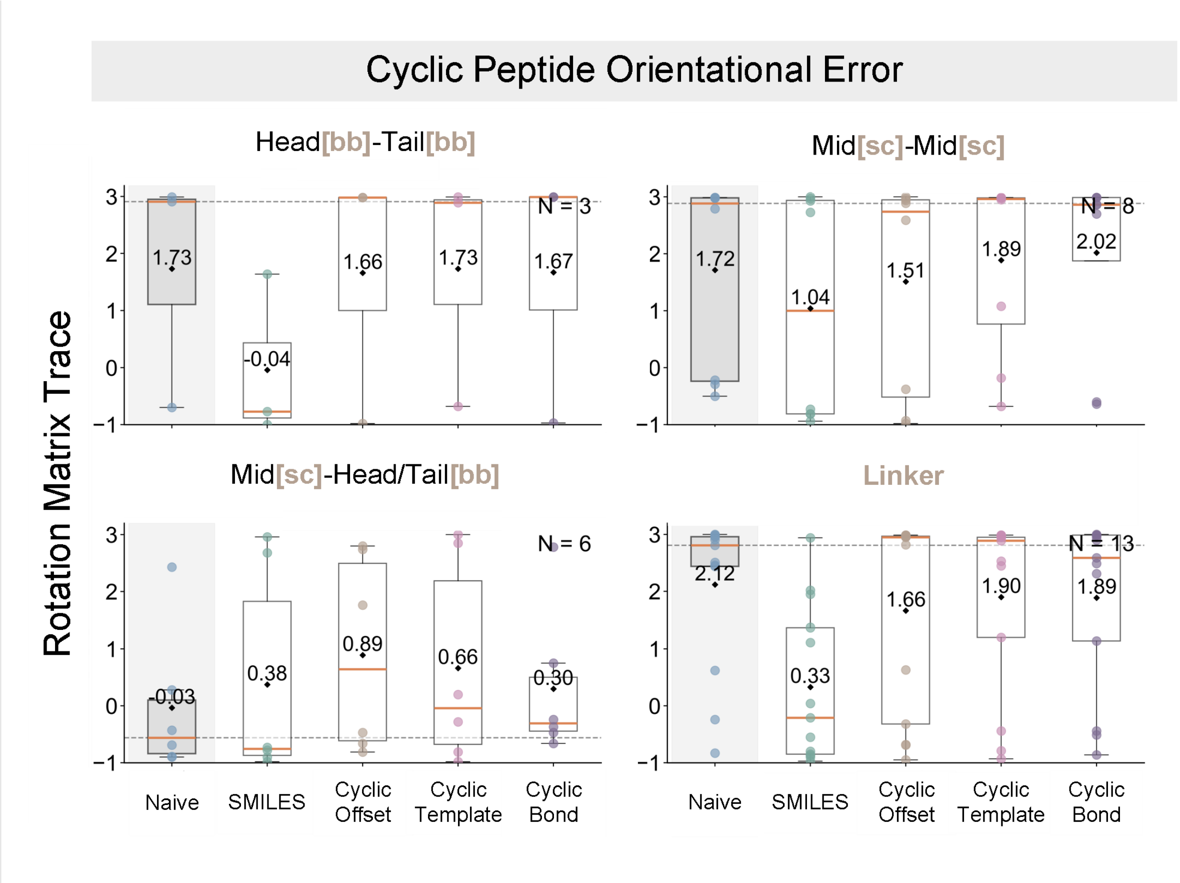


**Figure S4. Cyclic peptide orientational error evaluated using the rotation matrix trace.** *N* denotes the number of retained peptides per cyclization category after excluding severe positional failures (centroid distance > 10 Å). Higher rotation matrix trace values indicate closer orientational agreement with the experimental structure.

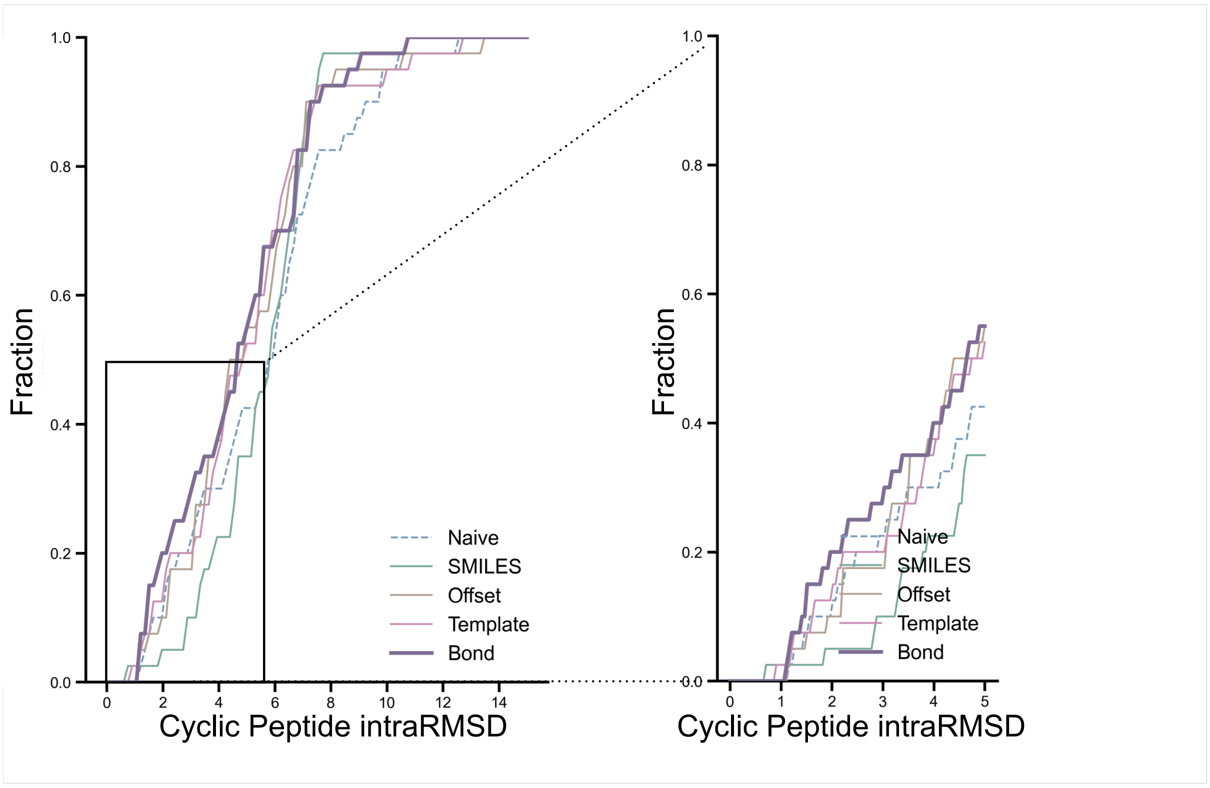


**Figure S5**. **Cumulative distribution of cyclic peptide interRMSD after superposition of predicted and experimental cyclic peptide structures.**

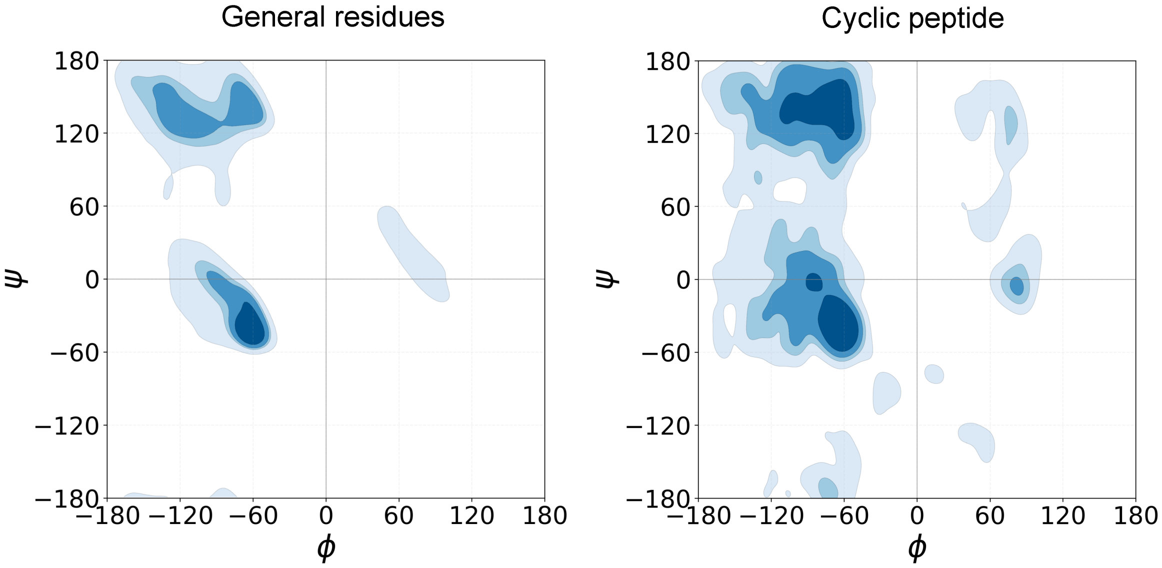


**Figure S6. Ramachandran distributions of general protein and cyclic peptides.** The left panel shows reference ramachandran distribution of general amino acid residues, derived from the Top8000 dataset of high-quality protein structures. The right panel shows the corresponding $\phi/\psi$ distribution of experimental cyclic peptides in the *cp40* dataset. The Ramachandran density was divided into four contour regions defined by cumulative probability levels of 92%, 72%, 58%, and 30%, with progressively darker colors indicating higher-density regions.

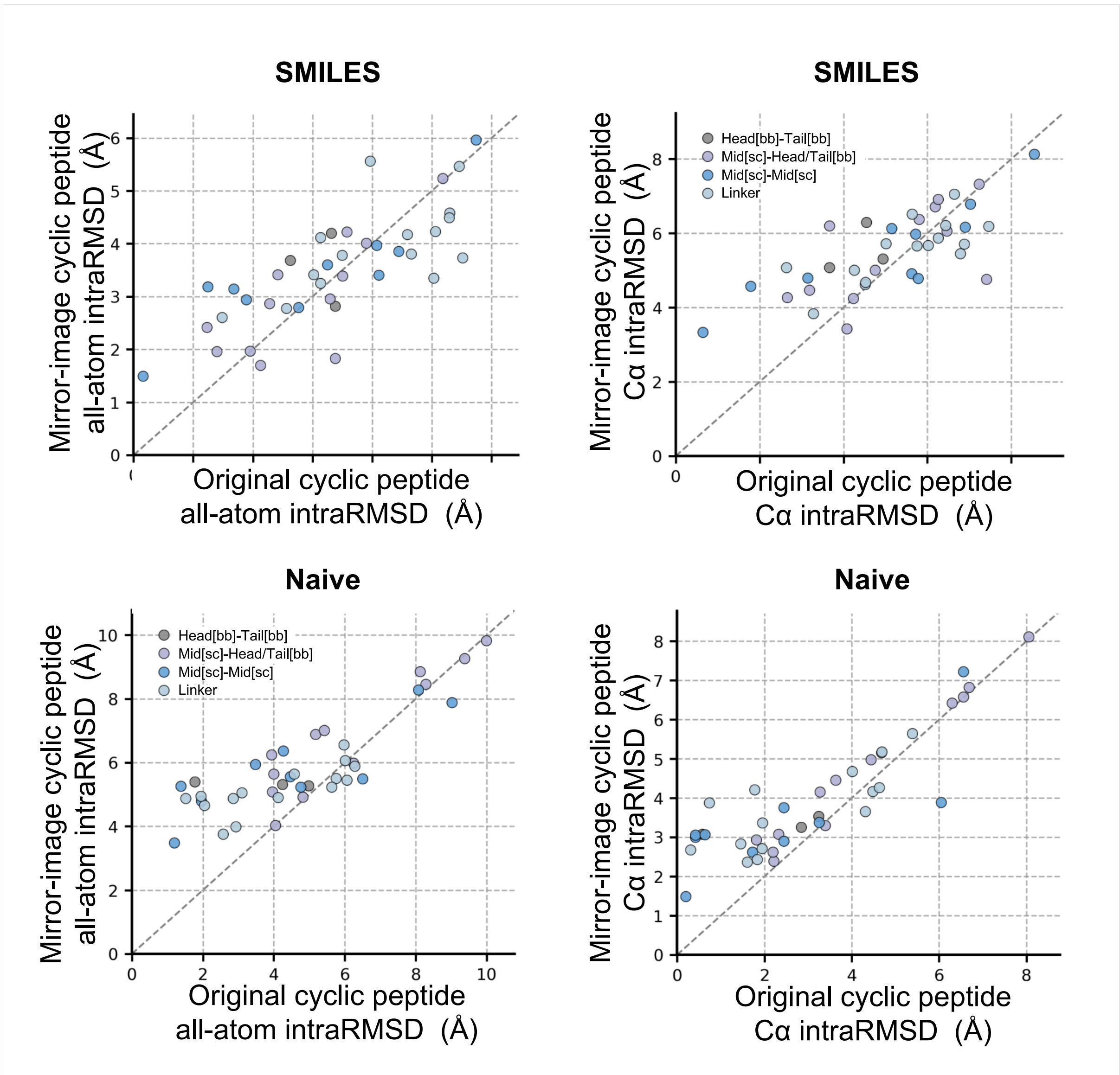



**Figure S7. Comparison global conformational handedness of the predicted peptides through a mirror-image comparison.**

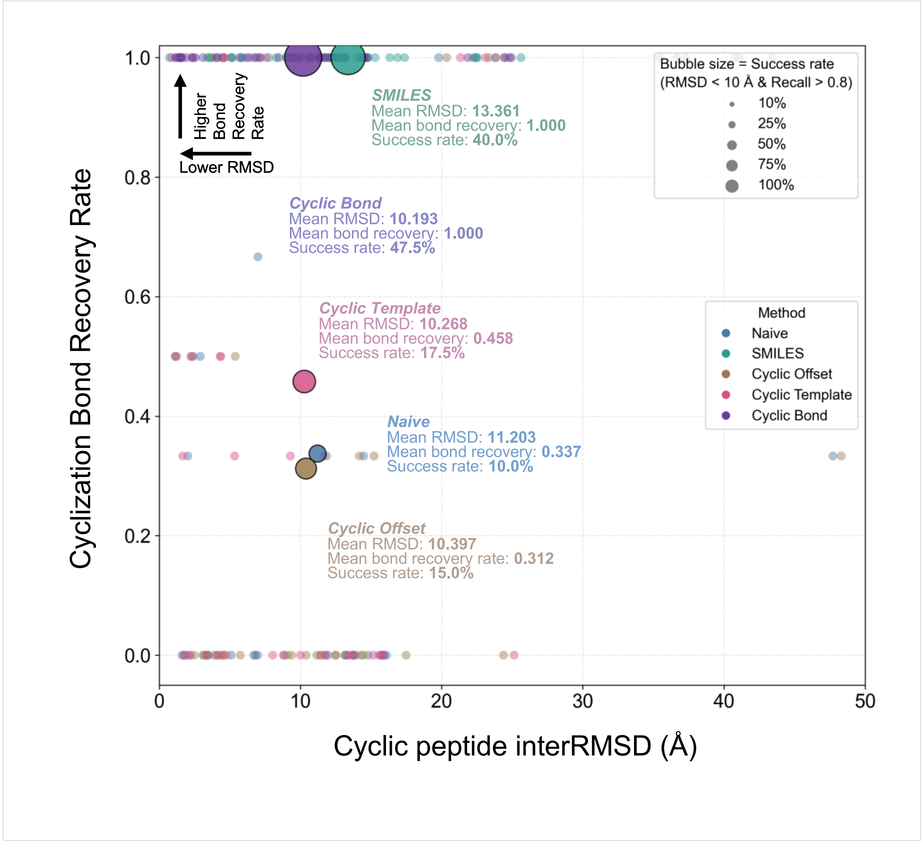



**Figure S8. Summary of prediction performance across five strategies.** The x-axis shows cyclic peptide all-atom interRMSD (Å) after receptor superposition, and the y-axis shows cyclization bond recovery rate. The upper-left region represents favorable predictions, characterized by lower RMSD and higher bond recovery. Small colored points represent individual predictions, whereas large outlined bubbles indicate the mean RMSD and mean bond recovery rate for each strategy. Bubble size represents the proportion of predictions satisfying both RMSD < 10 Å and bond recovery rate > 0.8.
